# Vaginal lavage alters behavior, blood pressure and heart rate in female rats

**DOI:** 10.64898/2026.11.30.768952

**Authors:** Kirstyn Denney, Sati Alexander, Rebecca Nalloor, Mykola Mamenko, Almira Vazdarjanova

**Author notes:** Corresponding Author: Almira Vazdarjanova, VA Augusta Health Care System and Augusta University, 1 Freedom Way, DD 6B110, Augusta GA 30904, USA.

## Abstract

The neurobiology of stress and fear is well studied in male animals, however many gaps remain unanswered regarding female behavior under stressful conditions. Previous work demonstrated that female rats behave differently than males under stressful conditions. A common explanation for observed sex differences is the effect of female sex hormone cycle on behavior. However, studies have failed to address if common methods used to measure naturally circulating sex hormones in female rats impact behavioral and physiological phenotypes. Vaginal lavage is a common strategy used to infer circulating sex hormone levels in female rats. We hypothesized that the lavage method alone contributes to sexual dimorphisms observed in behavior. To test this hypothesis, we examined female rat behavior under stressful and fearful conditions, with and without vaginal lavage. Rats that received daily lavage exhibited an altered unconditioned fear response, engaged in an anxioescapic behavior when no space for safety was available, and experienced improved fear extinction. Additionally, we examined heart rate and blood pressure and found that lavage is acutely stressful with no habituation. These findings implicate lavage procedures as a confound in behavioral testing and should be considered an acute stressor which contributes to anxioescapic behavior in female rats.

**Graphical Abstract:** 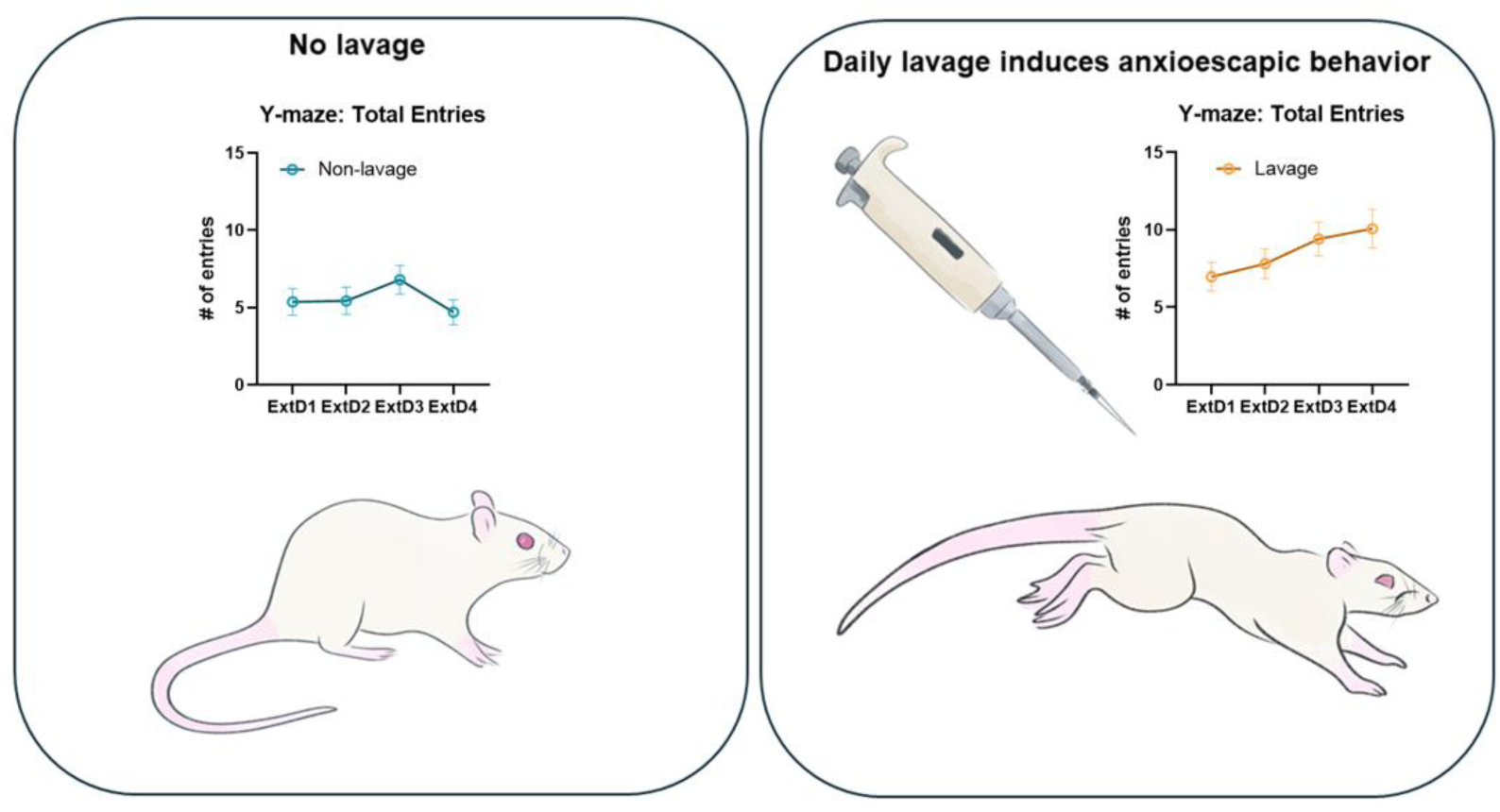

## Introduction

Sex differences in expression of fear behavior are well documented and appear conserved across multiple species [1,2,3,4,5,6,7]. Female rodents, for example, tend to favor active behavior strategies such as searching and escaping compared to males that tend to freeze when faced with a fearful stimulus [4,5,8,9]. These differences in fear behavior expression point to sex-biased fear processing [5,10,11,12]. Understanding the neurological basis of these sex-specific responses is important considering that there are multiple hypotheses that attempt to address differences in neural circuitry [1,13,14], chromosomal influences [15,16], distinct life experiences [17,18,19,20], and the modulatory effects of gonadal hormones [1,4,8].

Sex-specific behavioral differences have important implication for understanding fear disorders such as post-traumatic stress disorder (PTSD), anxiety, and phobias, which predominantly affect women [21]. The higher incidence in females suggests that biological sex may be a predisposition to acquiring fear disorders and should be explicitly accounted for in preclinical models. Rodent models are a suitable model for understanding such disorders because they recapitulate sex differences in fear expression, although variations by strain have been reported [5,7,9,22]. Additionally, utilizing rodent models within a controlled environment allows us to evaluate the impact of fluctuating female sex hormones to the pathophysiology of these disorders.

A notable biological difference between males and females is the variable levels of sex hormones that may explain some of the behavioral differences [4,8,23,24]. To this end, measuring hormones is an important consideration in studies that evaluate males and females. To evaluate hormonal contributions to fear behavior, researchers often track hormone levels in the blood across time. Blood sampling combined with ELISA offers a direct measure of circulating hormones [25,26], but it is invasive and stressful for the animal making it impractical for chronic measurements. A more commonly used technique involves vaginal cytology, where epithelial cells are sampled from the vaginal canal and the morphology is used to infer estrous cycle phase and therefore hormonal state. Sampling can be done via swabbing [27] or vaginal lavage with saline or distilled water using tools such as syringes or pipettes [28,29]. Of these methodologies, vaginal lavage is one of the least invasive procedures. However, even lavage is an invasive component that is absent when studying fear behavior in male rats.

An underappreciated variable in studies that perform estrous monitoring via vaginal lavage is the impact of repeated lavage sampling on the female animal’s stress levels and behavior. In our lab, we observed that female rats exhibited anxioescapic behavior under stress, unlike males. Importantly, the female rats were subjected to daily vaginal lavage, while males received gentle handling [5]. Here we tested the hypothesis that daily lavage itself is a stressor that alters behavior and physiological measures in female rats. We conducted a series of experiments comparing two groups: one received daily lavage, while the other received daily gentle handling similar to what male rats would experience. We found phenotypic group differences in unconditioned fear response, anxiety-like behavior, exploratory behavior, and fear extinction, as well as differences in blood pressure and heart rate. Combined, the data suggest that daily vaginal lavage is not a neutral manipulation but rather, a repeated acute stressor which can influence experimental outcomes, particularly in studies focusing on fear and stress. Having a clear understanding of how methods used to monitor estrous cycle impact behavior and physiology will increase rigor and reproducibility in studies evaluating sex differences.

## Materials and Methods

### Animals and groups

All animals were allowed to cycle naturally during experiments. Behavioral experiments were conducted during the light phase between 8:00 am and 5:00 pm. All behavioral procedures were approved by the Institutional Animal Care and Use Committee (IACUC) at the VA Augusta Health Care System and Augusta University.

#### Experiment 1

Young adult (2 months old) female (175–200 g) Sprague–Dawley rats (Charles River Laboratories Inc., MA, USA) (n=67, Non-lavage n = 30, Lavage n = 37) were used for behavioral assessment. Four cohorts of animals were evaluated: two cohorts were only lavaged, one cohort was only non-lavaged, and one cohort was a 50/50 split of lavaged/non-lavaged animals. One of the lavaged cohorts included animals that did not receive contextual fear conditioning (CFC), therefore these animals were not included in this study.

Behaviors observed under similar conditions for all cohorts within a group were comparable, therefore these data were combined. One cohort of lavaged animals were run under very low light conditions for the elevated plus maze (EPM) and were therefore excluded from EPM behavioral analysis to ensure appropriate comparisons were evaluated.

All animals were housed in pairs on a 12 h light/dark cycle (lights on at 7:00 am) with ad lib food and water. Starting three days after arrival, rats were handled for two to three minutes for three consecutive days prior to behavioral testing.

#### Experiment 2

A separate cohort of 2-month old female Sprague–Dawley rats (Envigo, Indianapolis, IN, USA) (n=10, 5/group) were used for blood pressure measurements. These animals were housed in pairs prior to surgery on a 12 h light/dark cycle (lights on at 6:00 am) with ad lib food and water. After undergoing abdominal surgery for implanting radiotelemetry devices, they were housed individually and allowed to recover for 2 weeks before lavage procedures.

### Lavage procedures and Estrous Analysis

Rats were habituated to the lavage procedures during handling. Briefly, a pipette with 200ul of dH20 (∼37 °C) was placed at the opening of the rat’s vaginal canal. The rat was lightly restrained by swaddling in a towel, and the water was pipetted in and out of the vaginal canal. The water was then placed on a slide and left to dry. To reduce the potential impact of the lavage procedure as a stressor, efforts were made to ensure that estrous sampling was minimally invasive and was as brief as possible. Lavage was performed at least two hours before behavioral testing.

Estrous samples were acquired from female rats daily during habituation and testing. Samples were placed on slides and stained with Shorr stain (MilliporeSigma, Burlington, MA). Briefly, slides were washed in 100 % MeOH for 3 minutes, then 1x PBS for 1 minute, followed by hematoxylin stain (Ricca, Arlington, TX) for 30 seconds. Slides were then washed in dH2O then 100 % EtOH for 1 minute. They were then placed in Shorr stain for 3 minutes, washed in 100 % EtOH for 1 minute, and finally in Histo-Clear II (National Diagnostics, Atlanta, GA) for 30 seconds. Classification of different estrous cycle stages was done by examining the slides under a standard light microscope (10x) by two independent observers using a cytological guide [30].

### Behavioral Testing

#### Scoring of common measures and procedures

An entry was scored when all four paws/the base of the tail of an animal crossed a defined line at the side of a quadrant or a maze arm. A crossing was defined as all four paws/the base of the tail crossing over the midline of the Shock Arm within the Y-maze apparatus. Locomotor activity was assessed with either the number of arm entries or the number of crossings. Each apparatus was cleaned with water between animals, except for the Y-maze which was cleaned with 20% ethanol.

#### Cat hair exposure (CH)

Animals were exposed for 3 minutes to a ball of cat hair (∼10 cm) obtained from a pathogen-free male cat and infused with ∼150ul of cat urine in a 32 cm × 32 cm × 50 cm box. Cat hair interactions were scored when the animal’s head was within 1 cm of, or front paws were in physical contact with the ball of cat hair. The number of entries into each quadrant of the box were recorded. Boli/urine (B/U) index was calculated as defined in Dixon-Melvin et al. 2022 [31].

#### Elevated plus maze (EPM)

Anxiety-like behavior was measured in the EPM 4 days after Cat Hair exposure. The EPM is plus-shaped with four 50 cm × 12 cm arms, elevated 84 cm above the floor. Two opposite arms are surrounded by 46 cm tall opaque black walls on three sides, and the other two are open, except for a 1 cm high ledge (Kinder Scientific, San Diego, CA). Each animal was introduced into the center area (10 cm × 10 cm) facing an open arm and allowed to explore freely for 5 minutes. As previously noted, the cohort that contained only lavaged animals were exposed to very low light conditions (∼10 lux in the open arms), which were significantly lower light conditions compared to the other groups, and therefore were excluded from EPM analysis but are shown in Supplemental Figure 1. The other three cohorts that were tested on the EPM were ran under comparable light conditions (open arms at ∼50 lux and closed arms at ∼6 lux).

#### Acoustic startle response (ASR)

The day after EPM, we tested ASR in a sound-attenuated startle chamber (SR-LAB, San Diego Instruments, San Diego, CA) with clear acrylic restraining tubes and background noise of 68 dB. Fifteen, 120dB acoustic bursts, 40 ms each, were delivered at random intervals (between 30–45 seconds). ASR was measured in arbitrary units.

#### Y-maze apparatus and Habituation

Contextual fear conditioning (CFC) and extinction were conducted in a specially constructed Y-maze as previously described [5,32]. The apparatus consists of three identically shaped arms (50 cm × 20 cm × 12 cm), separated by 120° and covered with translucent Plexiglass lids. One arm of the Y-maze (henceforth referred to as Shock Arm) was fitted with stainless steel walls and floor plates separated by a 1 cm gap in the floor. A foot shock could be administered through the plates. A removable wall was used to isolate the Shock Arm from the other arms during CFC. All arms had distinct visual and tactile cues. The day before CFC training, each rat was habituated to the Y-maze by allowing them to freely explore the apparatus for 5 minutes which also allowed us to assess whether they have a natural aversion/preference to any of the arms. Rats were introduced to the apparatus in the far end of the Shock Arm facing the short wall. Number of total arm entries were scored.

#### Contextual fear conditioning (CFC) training

CFC was performed in the isolated Shock Arm of the Y-maze apparatus. After 1 minute of free exploration, animals received two inescapable foot shocks (1 mA AC, 1 sec) delivered with a 30-second intertrial interval. Ninety seconds after the second foot shock the rats were returned to their home cages. Number of crossings before and after foot shock delivery were scored.

#### Avoidance fear extinction

The day after CFC, fear extinction was evaluated in the Y-maze with all arms open. Rats were reintroduced into one of the Safe Arms of the Y-maze (alternating arms each day) for 5 min per day for four consecutive days, without foot shocks. Time spent per arm, latency to enter the Shock Arm, number of Shock Arm entries, and number of total arm entries were scored. Successful avoidance fear extinction was defined as more entries, lower latency to enter or more time spent in the Shock Arm across days of extinction.

### Blood pressure monitoring

In Experiment 2, rats were implanted at 9 weeks old with HD-S10 telemeters (Data Sciences International, St. Paul, MN) into the abdominal aorta via a puncture incision, as described previously [33] and programmed to record for 10 seconds every 2 minutes. Rats were allowed to recover for 2 weeks, and baseline mean arterial pressure (MAP) was monitored for at least 3 days until stable reproducible outputs were achieved. Baseline blood pressure was selected at 7:00 am and represented as the average of 3 consecutive recordings. MAP, systolic blood pressure (SBP), diastolic blood pressure (DBP) and heart rate (HR) were tested continuously during baseline and a week with lavage. All rats (Lavage and Non-lavage) were handled on the first day of lavage, and for the remainder of the study the Non-lavage rats were not disturbed, except for cage changes. Lavage was performed in the morning between 7:00-9:00 am. Data were recorded 24/7 during the experiment period except when they were removed from the telemetry platforms for lavage and cage changes. Blood pressure data were analyzed using a custom Excel macro developed in the Mamenko Lab.

### Statistics

Unpaired t-tests were used to compare behavioral measures between Lavage and Non-lavage groups. Mixed design RM-ANOVA with factors Lavage and Time was used to compare Lavage and Non-lavage groups on behaviors during fear extinction, heart rate and blood pressure measurements. Tukey’s post-hoc tests were performed when there was a significant main effect or interaction.

Differences were considered statistically significant at p<0.05 using two-tailed tests (GraphPad Prism version 10.5.0 for Windows, GraphPad Software, San Diego, CA).

## Results

### Lavage biases unconditioned fear responses towards an active phenotype

To evaluate unconditioned fear responses in female rats with and without daily lavage, animals were exposed to a ball of cat hair infused with fresh cat urine and evaluated on their behavioral responses to the stimulus. Unconditioned fear responses were similar in the Lavage group when compared to the Non-lavage group as indicated by similar number of interactions with the ball of cat hair [t(55.93)=0.5524, p=0.5828] (Figure 1A). However, the Lavage group engaged in anxioescapic behaviors in the presence of a mild stressor with no escape for safety. Lavage rats made more total quadrant entries during cat hair exposure compared to Non-lavage rats [t(64.98)=3.157, p=0.0024] (Figure 1B).

**Figure 1.**
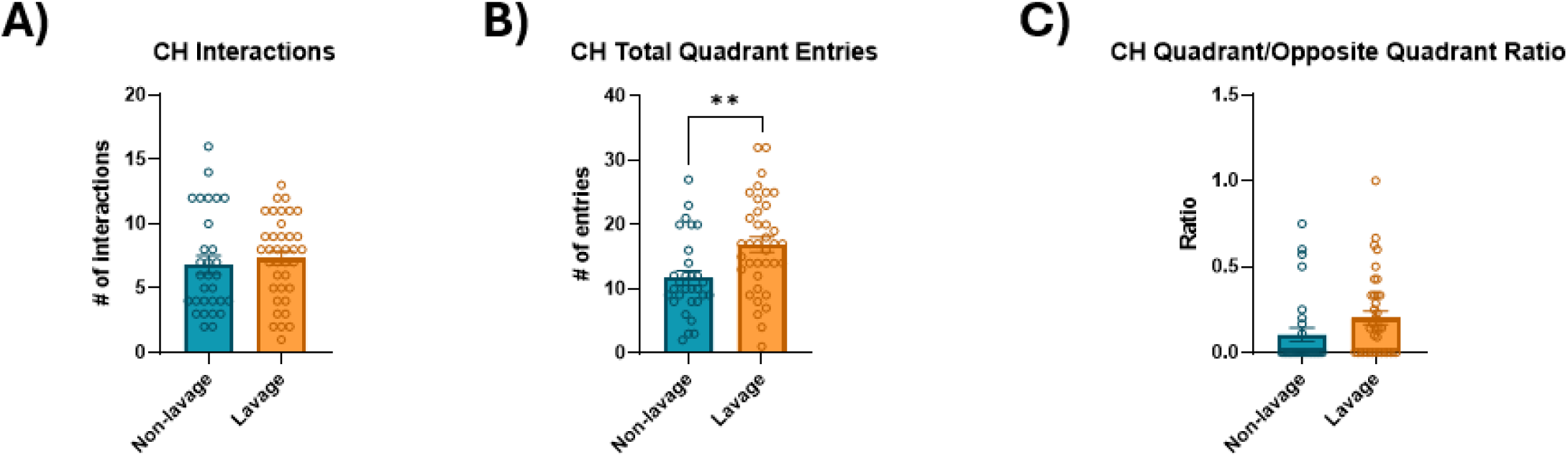
Unconditioned fear responses to cat hair exposure. A) Number of interactions with the ball of cat hair. B) Number of total quadrant entries in the box with cat hair. C) Ratio of entries into the cat hair quadrant divided by entries into diagonally opposite quadrant. Non-lavage n=30, Lavage n=37. **p<0.0021.

To evaluate fear perception, we examined the ratio of entries in the quadrant with the ball of cat hair over entries into the quadrant opposite the ball of cat hair (CH Quadrant/Opposite Quadrant Ratio; Figure 1C) and fear-induced autonomic responses (B/U index) as previously described in Dixon-Melvin et al., 2022 [31]. Presumably, less fearful animals enter the quadrant with the ball of cat hair more often than the opposite quadrant and have a lower B/U index. While Lavage animals had a slightly higher ratio than Non-lavage animals [t(64.55)=1.747, p=0.0854] (Figure 1C), there was no difference in autonomic fear responses (average Lavage B/U index = 3.68, average Non-lavage B/U index = 4.4; t-test p=0.1867). Together, these data suggest that both groups were perceiving and responding to the stimulus similarly, but Lavage rats were engaging in anxioescapic behavior.

### Lavage does not impact anxiety-like behavior or startle

Since we predicted that the lavage procedure would enhance stress, we evaluated anxiety-like behavior and startle in female rats with and without the lavage procedure on the Elevated Plus Maze (EPM). The number of entries in the open arms and time spent in the open arms are typical measurements of anxiety-like behavior, with higher values correlating with anxiolytic phenotypes. Lavage rats were no different from Non-lavage rats on all measures on the EPM, including total arm entries [t(37.36)=0.05965, p=0.9528] (Figure 2A), closed arm entries [t(44.81)=0.5171, p=0.6076] (Figure 2B), open arm entries [t(55.93)=0.5524, p=0.5828] (Figure 2C), percent time in closed arms [t(41.54)=0.7978, p=0.4295] (Figure 2D), and percent time in open arms [t(25.25)=0.4329, p=0.6688] (Figure 2E).

**Figure 2.**
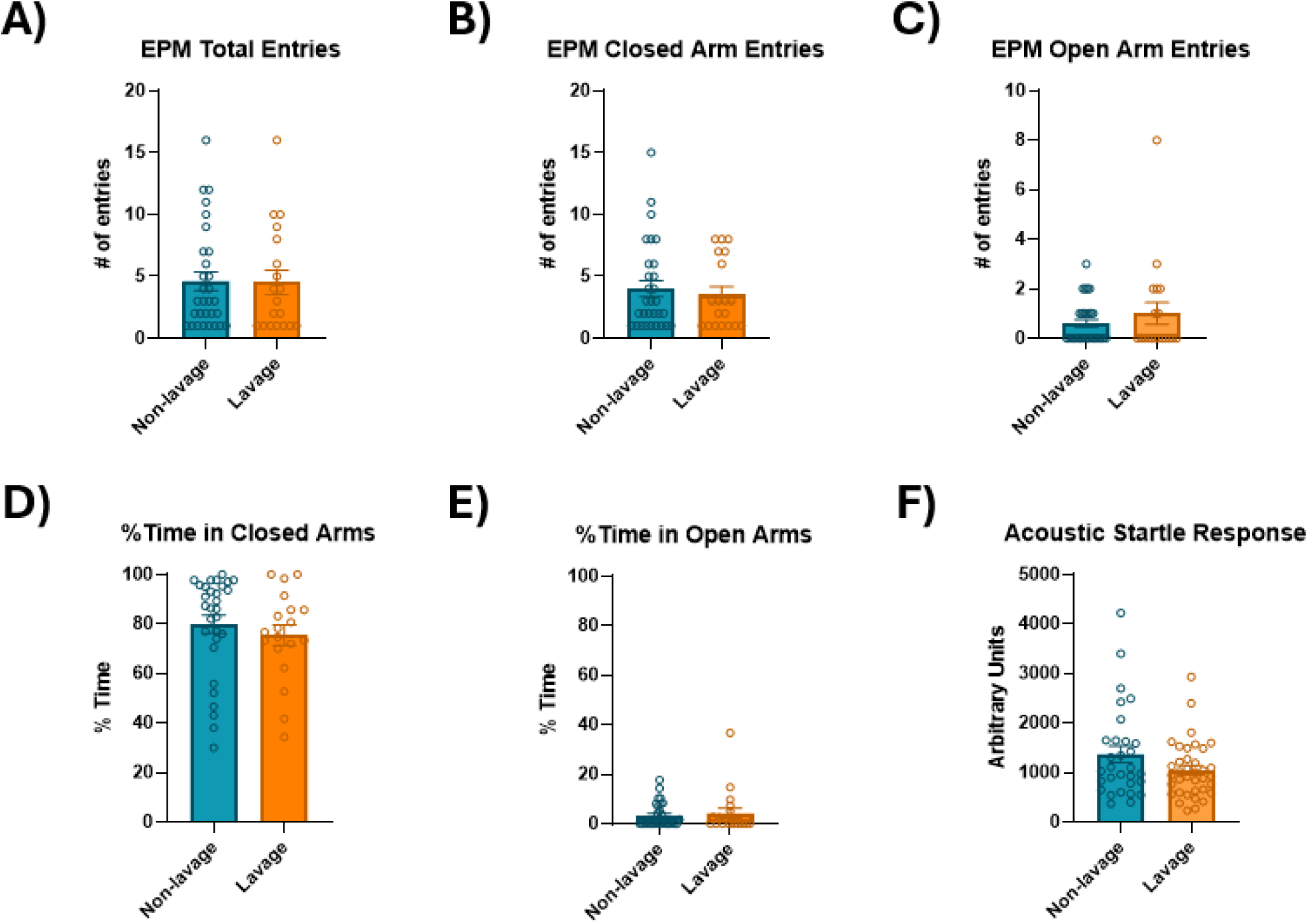
Anxiety-like behavior and acoustic startle response. A) Total arm entries on the EPM. B) Closed arm entries on the EPM. C) Open arm entries on the EPM. D) Percent time spent in the closed arms of EPM. E) Percent time spent in the open arms of EPM. F) Acoustic startle response. EPM: Non-lavage n=30, Lavage n=19. ASR: Non-lavage n=30, Lavage n=37.

As noted in Methods, one of the lavaged cohorts experienced altered lighted conditions during EPM evaluation and could not be combined with replicate cohorts. This cohort was exposed to very low light conditions (∼10 lux in the open arms), which led to significant differences in all measures of EPM compared to the other lavaged cohorts [total entries, t(32.87)=6.471, p<0.0001; closed arm entries, t(34.99)= 6.569, p<0.0001; open arm entries, t(27.39)=4.806, p<0.0001; time in closed arms, t(35.00)=3.476, p=0.0014; time in open arms, t(27.83)=4.226, p=0.0002] (Supplemental Figure 1A-E). This behavioral phenotype seen in low light conditions during EPM is well documented [34,35].

Additionally, to determine if lavage was inducing a behavioral response only in the initial exposure of the EPM, we evaluated the first minute of exposure, and found that lavage does not impact anxiety-like behavior [total arm entries, t(26.92)=0.5053, p=0.6175; open arm entries, t(25.17)=1.059, p=0.2999; closed arm entries, t(35.03)=0.2722, p=0.7871] (Supplemental Figure 2A-C).

We evaluated whether the enhanced active phenotype would also alters startle responses. In the ASR test, we found no significant differences between groups [t(46.35)=1.678, p=0.1001] (Figure 2F). Taken together, these data indicate that lavage does not impact anxiety-like behavior or startle responses.

### Lavage enhances spatial exploration

To determine if the lavage procedure impacted spatial exploration, potentially inducing an anxioescapic response, female rats with and without lavage were evaluated on the Y-maze during pre-CFC habituation, CFC, and fear extinction. Lavage rats generally had higher activity levels compared to the Non-lavage group. Lavage rats made more total entries during habituation to the Y-maze compared to Non-lavage rats [t(56.52)=3.379, p=0.0013] (Figure 3A). Similarly, there was a trend in higher crossings for Lavage rats before foot shocks during CFC [t(58.62)=1.754, p=0.0846] (Figure 3B). Crossing activity was suppressed in both groups after CFC foot shocks [t(62.05)=1.596, p=0.1156] (Figure 3C), indicating that both groups had an equivalent response to the foot shocks. This demonstrates that lavage induced anxioescapic behavior but did not interfere with the substantial fear response elicited by CFC.

**Figure 3.**
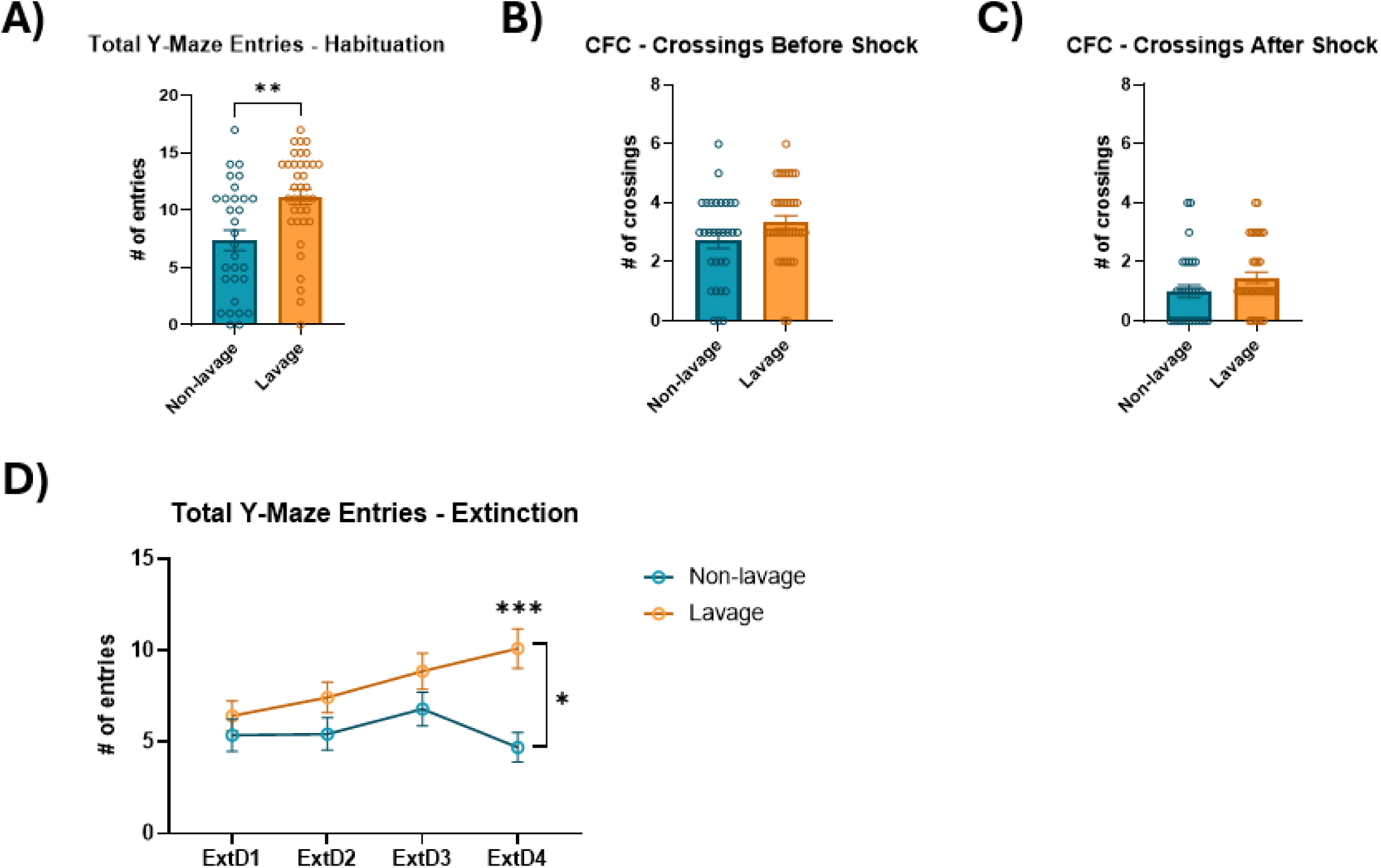
Locomotor behavior on the Y-maze during habituation, before and after foot shock during contextual fear conditioning and fear extinction. A) Total entries into any arm of the Y-maze during habituation. B) Crossings in the Shock Arm during contextual fear conditioning just before foot shock. C) Crossings in the Shock Arm just after foot shock. D) Number of total entries in the Y-maze across days of fear extinction. Non-lavage: n=30, Lavage: n=37. **p<0.0021, ***p<0.0002.

Lavage animals also displayed higher activity in total entries across days of extinction when foot shock was not present (Figure 3D). ANOVA on arm entries during extinction showed a significant effect of Lavage [F(1, 65)=5.346, p=0.0239], Time [F(2.878, 187.1)=6.028, p=0.0007] and Lavage x Time interaction [F(2.878, 187.1)=7.002, p=0.0002] (Figure 3D). Notably, the Lavage rats made significantly more total entries on Day 4 of Extinction than Non-lavage rats [p=0.0002] (Figure 3D). Combined, the data suggest that Lavage rats engage in more anxioescapic behavior compared to Non-lavage rats, indicating that lavage enhances escape behavior elicited by stressful and fearful conditions when there is not an opportunity for safety.

### Lavage enhances avoidance fear extinction

To assess whether lavage influences only unconditioned responses to fear-eliciting and anxiogenic stimuli or if it also affects memory of a traumatic event and subsequent learning-of-safety after fear conditioning, i.e. fear extinction, we analyzed both groups’ avoidance of the ShA over four days of extinction following CFC. There was no effect on CFC memory as evidenced by a similar latency to enter the ShA on day 1 of extinction [p=0.4681] (Figure 4A).

**Figure 4.**
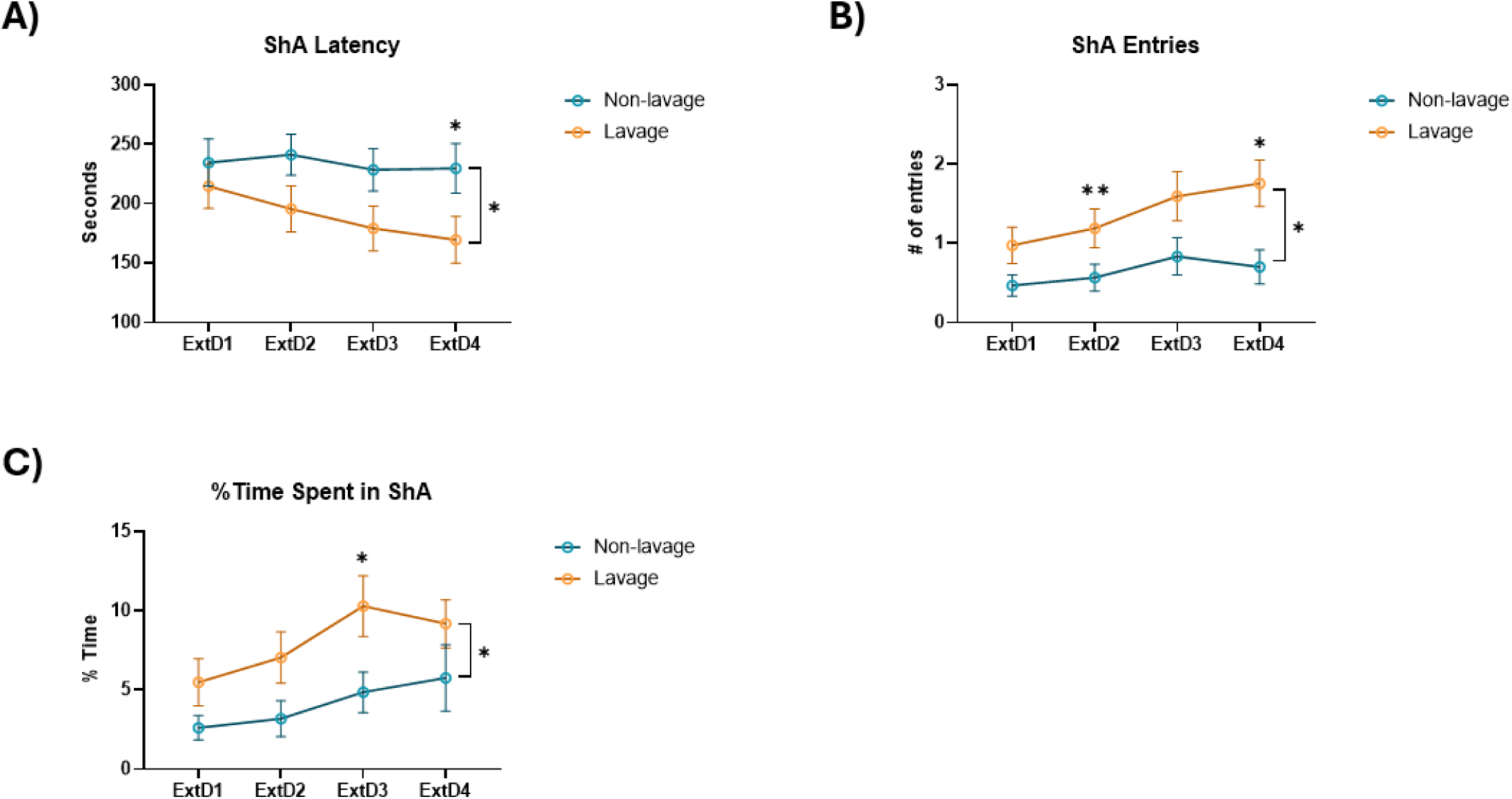
Avoidance fear extinction in the Y-maze Shock Arm. A) Latency to enter the Shock Arm. B) Entries into the Shock Arm. C) Percent time spent in the Shock Arm. Non-lavage: n=30, Lavage: n=37. *p<0.0332, **p<0.0021.

Lavage appeared to enhance learning-of-safety as revealed by a significant Lavage effect [F(1, 65)=4.113, p=0.0467] on ShA Latency across extinction days. There was no Time effect [F(2.817, 183.1)=1.482, p= 0.2230] or Lavage x Time interaction [F(2.817, 183.1)=0.7715, p=0.5040] (Figure 4A). Notably, Lavage rats entered the ShA sooner than the Non-lavage rats on extinction day 4 [p=0.0406]. Correspondingly, ShA entries and time spent in the ShA followed a similar pattern (ShA entries: Lavage effect [F(1, 65)=6.000, p=0.0170], Time effect [F(2.951, 191.8)=6.424, p=0.0004], Lavage x Time interaction [F(2.951, 191.8)=1.423, p=0.2378]; Time spent in ShA: Lavage effect [F(1, 65)=4.396, p=0.0399],Time effect [F(2.904, 188.8)=6.355, p=0.0005], Lavage x Time interaction [F(2.904, 188.8)=0.6318, p=0.5903]) (Figures 4B&C).

Memory for initial learning-of-safety also appeared enhanced in Lavage rats as they made more entries into the ShA on extinction day 2 [p=0.0410] and continued to do so on day 4 [p=0.0049]. Additionally, Lavage rats spent more time in the ShA than Non-lavage rats on extinction day 3 [p=0.0211] (Figure 4C).

Paradoxically, the anxioescapic behavior displayed in an avoidance task seems to have resulted in a better opportunity to acquire the new contingency, i.e. the previously aversive context is now ‘safe’, and thus, resulted in better fear extinction. Due to lavaged animals entering the ShA sooner, having more entries into the ShA, and spending more time in the ShA without receiving additional foot shocks, learning of safety was reinforced in the Lavage group and resulted in enhanced fear extinction compared to the Non-lavage group. These data, in combination with others presented here, suggest that female rats that undergo daily lavage demonstrate anxioescapic behavior not only in response to unconditioned fear and anxiogenic stimuli (such as with the cat hair exposure), but also in response to conditioned cues (a place previously paired with a foot shock), and may have better learning-of-safety, specifically when there is no opportunity of a space for safety (such as the closed arms of the EPM).

### Lavage alters blood pressure and heart rate response

To determine if lavage induced autonomic changes in the rats, we examined Mean Arterial Pressure (MAP) and Heart Rate (HR) in a separate cohort of animals that were implanted with telemeters. We examined the first 60 minutes (mins) after lavage and compared MAP and HR of the Lavage rats to the same time period in Non-lavage animals. Figures 5A and 5C show daily traces for MAP and HR for the first 6 days of lavage overlaid. There was an increase in MAP and HR in the Lavage animals that returned to control levels within 60 minutes, indicating that the physiological response of Lavage animals return to baseline over the course of an hour. Importantly, when evaluating MAP and HR at the time point of 2 minutes immediately following lavage treatment during the first 6 days of lavage (Figures 5B,D), we found that Lavage rats maintained high MAP and HR that did not habituate within 6 days. MAP 2-minute analyses had significant effect of Lavage [F(1,8)=40.41, p=0.0002], but not Time [F(5,40)=0.4612, p=0.8026] or Lavage x Time interaction [F(5,40)=0.8931, p=0.4949]. HR 2-minute analyses had significant effect of Lavage [F(1,8)=53.47, p<0.0001], but not Time [F(2.545,20.36)=0.7524, p=0.5136] or Lavage x Time interaction [F(2.545,20.36)=0.6884, p=0.5470].

**Figure 5.**
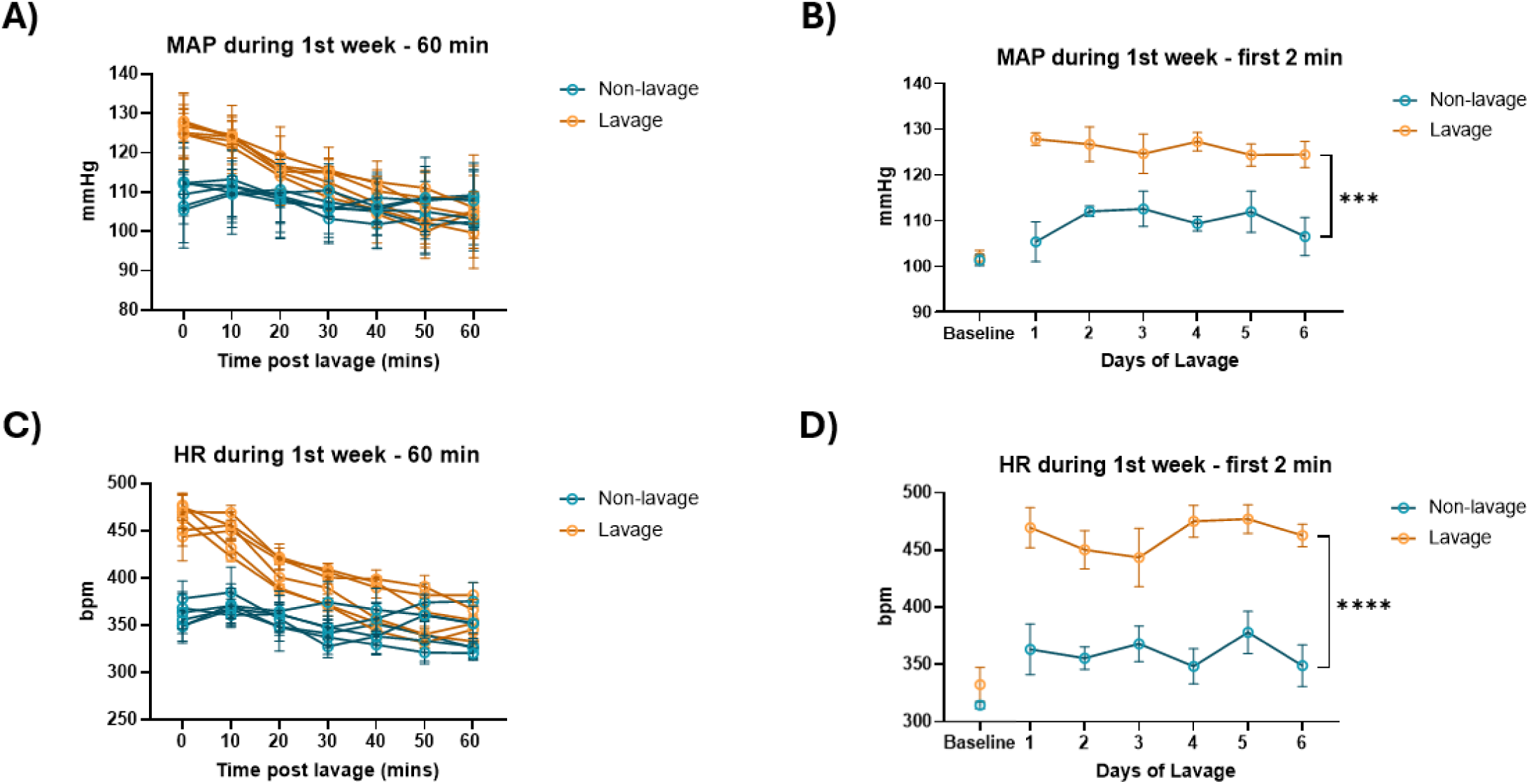
Blood pressure and heart rate responses to the first week of lavage. A) Mean Arterial Pressure (MAP) in the first 60 minutes after lavage or handling with each line representing one day. B) The first 2 minutes of MAP after lavage or handling for the first 6 days. C) Heart Rate (HR) in the first 60 minutes after lavage or handling with each line representing one day. D) The first 2 minutes of HR after lavage or handling for the first 6 days. Non-lavage (black line): n=5, Lavage (purple line): n=5. ***p<0.001, ****p<0.0001.

ANOVA statistics for MAP for each of the first 6 days of lavage treatment demonstrated significant effects for Lavage, Time and Lavage x Time interaction, in the first three days (Table 1). However, the Lavage effect on MAP was lost on day four (Table 1). ANOVA statistics for HR for each of the first 6 days of lavage treatment demonstrated significant effects for Lavage, Time and Lavage x Time interaction, for all six days (Table 2).

**Table 1.** MAP statistics for Non-lavage vs Lavage group comparisons over the first 60 minutes for each of the first 6 days of lavage. Non-lavage: n=5, Lavage: n=5.

|  | **Day 1** |  |  | **Day 2** |  |  | **Day 3** |  |  |
| Effect | F | p | 1-b | F | p | 1-b | F | p | 1-b |
|---|---|---|---|---|---|---|---|---|---|
| Lavage | (1,8)=11.35 | 0.0098 | 0.848 | (1,8)=8.99 | 0.0171 | 0.754 | (1,8)=6.616 | 0.0330 | 0.617 |
| Time | (1,6)=5.79 | 0.0001 | 0.996 | (1,6)=7.15 | <0.0001 | 1.000 | (1,6)=6.48 | <0.0001 | 0.999 |
| Lavage x Time | (6,48)=6.94 | <0.0001 | 0.999 | (6,48)=3.13 | 0.0114 | 0.886 | (6,48)=3.63 | 0.0048 | 0.935 |
|  | **Day 4** |  |  | **Day 5** |  |  | **Day 6** |  |  |
| Effect | F | p | 1-b | F | p | 1-b | F | p | 1-b |
| Lavage | (1,8)=3.021 | 0.1204 | 0.324 | (1,8)=3.041 | 0.1193 | 0.326 | (1,8)=1.85 | 0.2107 | 0.216 |
| Time | (1,6)=14.44 | <0.0001 | 1.000 | (1,6)=13.90 | <0.0001 | 1.000 | (1,6)=21.54 | <0.0001 | 1.000 |
| Lavage x Time | (6,48)=4.86 | 0.0006 | 0.986 | (6,48)=1.10 | 0.1011 | 0.641 | (6,48)=8.03 | <0.0001 | 1.000 |

**Table 2.**
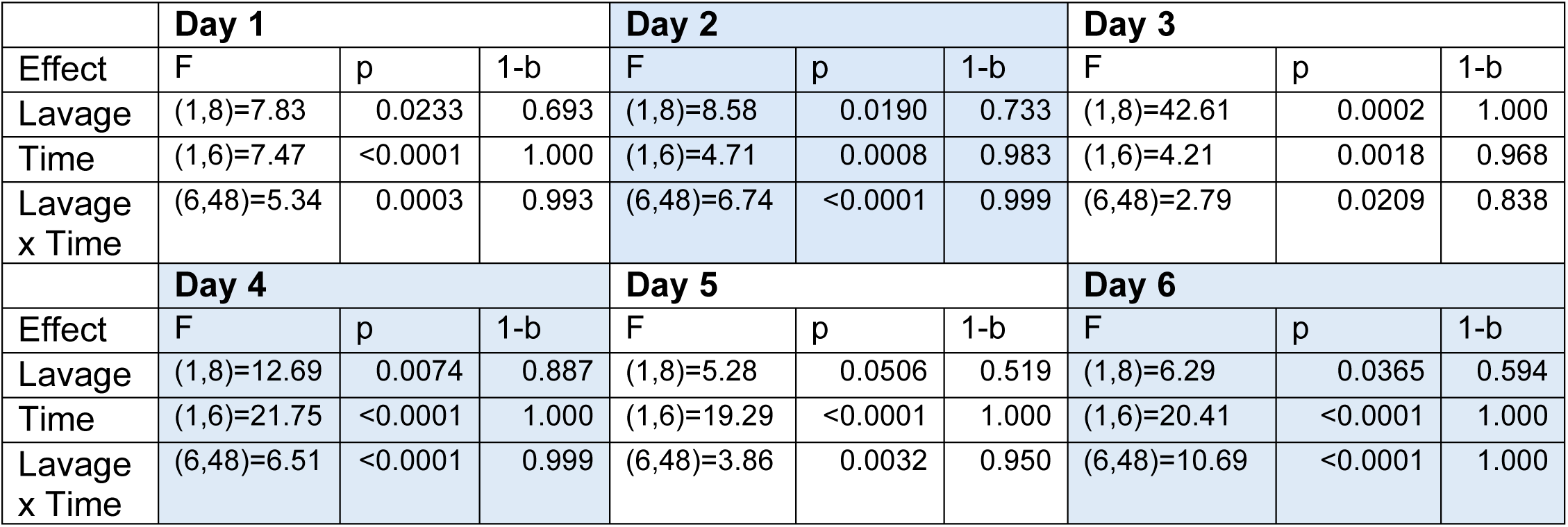
HR statistics for Non-lavage vs Lavage group comparisons over the first 60 minutes for each of the first 6 days of lavage. Non-lavage: n=5, Lavage: n=5.

Taken together, while MAP and HR returned to baseline after 60 minutes, the immediate response did not habituate with repeated days of lavage treatment, further suggesting that daily lavage acts as a repeated acute stressor for female rats.

### Estrous cycle impacts locomotor activity and learning-of-safety

When evaluating the cohorts used within the Lavage group for behavioral differences that may have been influenced by the estrous cycle, we found that rats in proestrus tended to display higher locomotor activity and possibly less anxiety than those in metestrus and diestrus phases, as demonstrated in the EPM (EPM total entries [F(2,16)=14.30, p=0.0003; P v E, p=0.0130; P v MD, p=0.0002], EPM closed arm entries [F(2,16)=17.73, p<0.0001; P v E, p=0.0060; P v MD, p<0.0001], EPM open arm entries [F(2,16)=3.780, p=0.0453; P v MD, p=0.0360], EPM time in closed arms [F(2,16)=10.25, p=0.0014; P v E, p=0.0132; P v MD, p=0.0010]) (Figures 6A-D). However, it should be noted that there was no difference in time spent in the open arms of the EPM [F(2,13)=2.998, p=0.0850] (Figure 6E), which suggests that higher locomotor activity, and not anxiety, may account for the observed differences.

**Figure 6.**
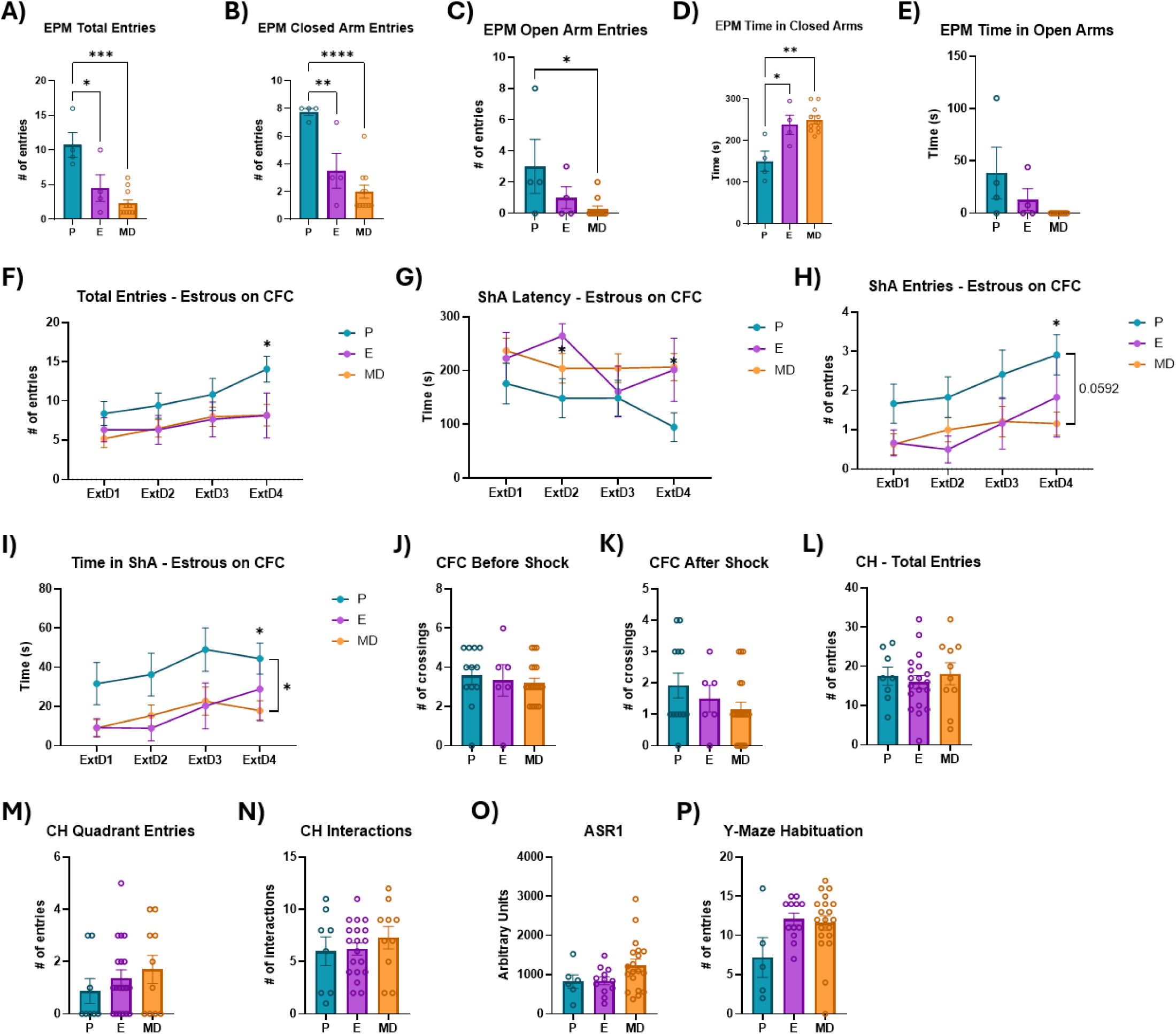
Estrous phase impact on behavior measures. A) Total arm entries in EPM; P: n=4, E: n=4, MD: n=11. B) Closed arm entries in EPM; P: n=4, E: n=37, MD: n=5. C) Open arm entries in EPM. D) Time spent in closed arms in EPM. E) Time spent in open arms in EPM. F) Number of crossings during CFC before shock. G) Number of crossings during CFC after shock. H) Total arm entries across extinction days when grouped based on estrous phase on CFC day. I) ShA latency across extinction days when grouped based on estrous phase on CFC day. J) ShA entries across extinction days when grouped based on estrous phase on CFC day. K) Time spent in the ShA across extinction days when grouped based on estrous phase on CFC day. L) Total quadrant entries during CH exposure. M) Total CH quadrant entries. N) Number of interactions with CH. O) Acoustic Startle Response. P) Total entries during Y-Maze habituation. A-E: P n=4, E n=4, MD n=11. F-G: P n=12, E n=6, MD n=19. H-K: P n=7, E n=12, MD n=18. L-N: P n=8, E n=19, MD n=10. O: P n=6, E n=12, MD: n=19. P: P n=5, E n=12, MD n=20. *p<0.0332, **p<0.0021, ***p<0.001, ****p<0.0001.

Being in proestrus during days 1-3 of extinction did not impact locomotion, CFC memory, or learning-of-safety (Supplemental Figure 3A-L). Proestrus demonstrated better learning-of-safety on day 4 of extinction, which corresponds with being in proestrus during CFC [ExtD4: total entries, p=0.0158; ShA latency, p=0.0122; time in ShA, p=0.0344; ShA entries, p=0.0201] (Supplemental Figures 3M-P).

Correspondingly, estrous phase at the time of CFC appeared to effect learning-of-safety. Animals in the proestrus phase during CFC (proestrus-CFC) had better fear extinction and learning-of-safety compared to those in estrus (estrus-CFC) or metestrus/diestrus (MD-CFC) phases. This was demonstrated by strong effects when evaluating time spent in the ShA (Estrous effect [F(2,34)=3.968, p=0.0283], Time effect [F(2.783,94.61)=4.898, p=0.0041], Estrous x Time interaction [F(5.565,94.61)=0.4649, p=0.8200]) (Figure 6I). Additionally, proestrus-CFC rats spent more time in the ShA on day 4 than MD-CFC [p=0.0273]. ShA entries also had a trend for an Estrous effect [F(2,34)=3.075, p=0.0592] and had a Time effect [F(2.889,98.24)=7.305, p=0.0002], but no Estrous x Time interaction [F(5.779,98.24)=1.042, p=0.4021], and there were differences on day 4 between proestrus-CFC and MD-CFC [p=0.0216] (Figure 6H). Additionally, proestrus-CFC rats entered the ShA sooner than estrus-CFC rats on day 2 [p=0.0392] and sooner than MD-CFC on day 4 [p=0.0139] (Figure 6G).

Increase in locomotor activity in the proestrus-CFC group does not appear to explain these results, because there were no Estrous effects in total entries or ShA latency during extinction (Total entries: Estrous effect [F(2,34)=2.359, p=0.1098], Time effect [F(2.721,92.51)=7.333, p=0.0003], Estrous x Time interaction [F(5.441,92.51)=1.014, p=0.4172]; ShA latency: Estrous [F(2, 34)=2.387, p=0.1072], Time [F(2.820,95.88)=2.714, p=0.0525], Estrous x Time [F(5.640,95.88)=1.330, p=0.2540]) (Figure 6F&G).

No other measurements were significantly different, suggesting that estrous phase does not impact autonomic fear responses (CH total entries [F(2,34)=0.2841, p=0.7545], CH quadrant entries [F(2,34)=0.7033, p=0.5020], CH interactions [F(2,34)=0.5066, p=0.6070]) (Figures 6L-N) or startle behavior [F(2,34)=2.546, p=0.0933]. Additionally, there were no differences observed when measuring exploration within the Y-maze during habituation prior to CFC and extinction [F(2,34)=3.057, p=0.0602], and when evaluating crossings during CFC before [F(2,34)=0.2747, p=0.7615] (Figure 6F) or after [F(2,34)=1.606, p=0.2155] (Figure 6G) foot shocks were administered.

## Discussion

Lavage procedures are commonly used in studies involving the influence of female hormonal cycles. Here we show that the lavage procedure itself, even when designed to be minimally stressful, induces both behavioral and physiological markers of stress: 1) increased activity during cat hair exposure, 2) increased activity in the Y-maze during habituation and fear extinction, 3) faster fear extinction, 4) elevated Mean Arterial Pressure (MAP) and Heart Rate (HR) after lavage procedure, and 5) no habituation across days of initial elevation of MAP and HR after lavage. Additionally, we observed that rats in proestrus had elevated locomotor activity during Elevated Plus Maze (EPM) testing. Furthermore, rats in proestrus during trauma engaged in more locomotor behavior during extinction causing them to undergo faster fear extinction. Combined, these results support the tested hypothesis that daily lavage is a non-habituating, repeated acute stressor that elevates physiological markers of stress, alters behavior in other stress-inducing conditions such that it triggers anxioescapic behavior when no opportunity for safety is available, and can indirectly enhances fear extinction.

### Lavage triggered anxioescapic behavior when no space-for-safety was available and led to better avoidance fear extinction

The increased activity of Lavaged animals during cat hair exposure (Figure 1B) demonstrates an increase in anxioescapic behavior, which we have previously shown to be increased in Lavaged female rats during avoidance fear extinction [5]. Anxioescapic behavior is characterized by increased locomotor activity specifically in fear and anxiety inducing situations [5,36,9]. The increased activity was not due to decreased fear or inability to respond to a stressor, as lavaged and non-lavaged animals did not differ in their autonomic fear responses (see next paragraph). The increased activity in the Lavaged rats was, in part, due to anxioescapic behavior being induced by anxiogenic conditions paired with no space-for-safety. The closest option for safety during cat hair exposure was the quadrant opposite to the cat hair. While Lavaged rats had a higher ratio of cat hair quadrant entries to opposite quadrant entries than Non-lavaged rats (Figure 1C), both groups entered the opposite quadrant more than the cat hair quadrant. This suggests that while both groups were seeking safety, Lavaged rats engaged in a more active response in their escape and safety-seeking efforts.

Lavage did not interfere with the physiological expression of fear. During cat hair exposure, Lavaged rats had similar-to-controls fecal boli and urine index (B/U Indices), suggesting comparable physiological responses to an acute stressor. It should be clarified that although exposure to a cat/cat odor can be a very potent stressor that is used in animal PTSD models [37,38], we have previously demonstrated that the cat hair stimulus with a short duration (3 min), as used here, is a mild stressor that does not induce conditioned fear responses but influences long-term behavior that allows us to identify rats susceptible to a PTSD-like phenotype before emotional trauma [39, 40]. Thus, lavage itself did not alter the stress elicited in the animals by the presence of an unconditioned fear stimulus, similar to data that has been shown previously [31,39,41], but it did increase baseline anxiety-like behaviors demonstrated by an increase in anxioescapic behavior when no opportunity for safety was present.

Additionally, lavaged rats showed increased spatial exploration (Figures 3A&D). Similar to cat hair exposure, when there was no space-for-safety, an anxioescapic behavioral phenotype was induced, as seen in the Y-maze. Lavaged rats made more total arm entries in the Y-maze during habituation (Figure 3A) and fear extinction (Figure 3D). This further demonstrated that Lavaged animals may have a higher drive for seeking-of-safety that is induced by the daily acute stressor of lavage procedure and triggered by anxiogenic conditions paired with no option for an escape to safety.

The anxioescapic behavior triggered by daily lavage had an unexpected “benefit” during avoidance fear extinction. While Non-lavaged rats almost entirely avoided the Shock Arm and thus did not get the opportunity to learn that it was no longer associated with foot shock, the Lavaged rats showed increased locomotion in the maze and entered into the Shock Arm significantly more frequently than Non-lavaged rats (Figure 4B) allowing them to learn the new contingency quicker, that the previously shock-paired context no longer predicts foot shock. This, in turn, allowed Lavaged rats to display better fear extinction over time than Non-lavaged rats. This was not due to poor fear conditioning in the Lavage group as these rats had comparable avoidance of the Shock Arm on extinction day 1 to Non-lavaged rats (Figure 4A).

It should be noted that this “advantage” is likely restricted to situations where avoidance is an option but safety is not. When Lavaged rats are placed directly into the shock context with no possibility to avoid the shock cues, anxioescapic behavior is triggered instead of freezing (the typical behavioral response of males but not females) which could, and has been, inaccurately interpreted as impaired learning-of-fear and fear extinction (for a more detailed discussion and data see references 5 and 9).

### Daily lavage does not alter anxiety-like responses on the EPM or acoustic startle response

When the opportunity for safety is present, such as the closed arms of the EPM, Lavaged rats did not show the anxioescapic phenotype (Figure 2A-E). While measures on the EPM are a classic tool for evaluating anxiety-like behavior, multiple evaluations should be used to determine a comprehensive anxiety-like phenotype, because anxiety could be triggered by many factors (e.g. height, light, open space, etc). Additionally, rats engage in thigmotaxis, a tendency to be close to vertical surfaces [42], and prefer to seek safety in anxiogenic conditions. This may contribute to Lavaged rats not engaging in anxioescapic behaviors during the EPM and remaining in the closed arms similar to Non-lavaged rats.

Additionally, lavage did not induce changes in the acoustic startle response to an unconditioned loud sound (Figure 2F). Acoustic startle response may be a measure that is more appropriate for male rats than females, and biological factors contributing to sex differences may account for this. The caudal pontine reticular nucleus (PnC) is primarily responsible for generating a response to loud acoustic stimuli [43]. There is evidence that the PnC is sexually dimorphic and it has been demonstrated that male rats are more sensitive to startle responses compared to female rats due to increased expression of phosphorylated cAMP response element binding protein-expressing giant neurons within the PnC of male rats [44].

### Daily lavage is a repeated acute stressor affecting cardiovascular systems

If daily lavage is an acute stressor, MAP and HR will be elevated in Lavaged rats immediately after the lavage procedure. This prediction was supported by the data, and it was extended to show that this initial stress response resolved within 60 min (Figure 5B&D, Tables 1 and 2), consistent with it being an acute stressor. However, this stress response was renewed every day with a similar initial magnitude suggesting that daily lavage is a repeated stressor that does not habituate with daily exposure. We suspect that the immediate responses of MAP and HR following the lavage procedure did not directly induce the behavioral phenotypes, as lavage-induced elevations in MAP and HR return to baseline in less than 60 minutes (Figure 5), while behavioral testing (Figures 1-4) was initiated at least 2 hours after lavage. Thus, we propose that the repeated acute stressor induces plasticity changes within the brain systems responsible for the expression of fear and anxiety behaviors (i.e. basolateral and central amygdala, bed nucleus of the stria terminalis, medial prefrontal cortex, etc) which result in altered behavioral responses to subsequent stressors even when the physiological responses have returned to baseline. A related prediction is that as females experience repeated stressors, they may become sensitized and thus, over time, more anxious. These predictions will be tested in future experiments.

### Estrous may impact locomotor activity and fear conditioning

Evidence suggests that females in proestrus engage in more locomotor activity than any other phase of the estrous cycle [36,45]. Our data supports this evidence, as our rats in proestrus engaged in more locomotor activity on the EPM (Figures 6A-E) and during fear extinction (Figures 6F&H). Similar to the “advantage” on fear extinction demonstrated in Lavaged rats that engaged in anxioescapic behaviors, rats that were in proestrus on the day of trauma (CFC) engaged in more total and Shock Arm entries (Figures 6F&H) during subsequent extinction. This increased locomotor activity allowed them to learn the new contingency, the shock context was no longer paired with shock, and extinguish fear better than rats that were in other phases of the estrous cycle during CFC.

In our discussion we are not considered procedures from ovariectomized rats because this model is not comparable to Lavaged rats. Exogeneous administration of estradiol is not equivalent to endogenous cycling of sex hormones [46,47].

### Paired association between behavioral and physiological responses

As suggested above, the lavage-induced physiological responses appear to not directly underly the behavioral responses, although the measurements were evaluated in different groups of animals. However, repeated stimulation of the sympathetic nervous system may alter behavioral responses to anxiogenic stimuli over time.

Interestingly, Lavaged rats recover faster over time physiologically, demonstrated by an observed group effect for MAP, which decreases over days of lavage and was not statistically significant by Day 4 (Table 1). This observation was restricted to MAP and not HR. The lack of accommodation in the recovery of elevated HR could potentially be caused by altered sensitivity of the baroreflex. Under prolonged or chronic stress, the baroreflex undergoes reduced capacity to mitigate prolonged stress responses, which may present as a consistently elevated heart rate and decreased MAP due to sustained sympathetic nervous system activation [48,49].

## Summary

Taken together, the current set of results demonstrates that daily lavage is a repeated acute stressor that leads to altered behavior during subsequent stressors, favoring an anxioescapic phenotype when no space for safety is available. Additionally, daily lavage is a non-habituating acute stressor physiologically that impacts blood pressure and heart rate. Therefore, it warrants careful consideration in experimental design and reporting in methods when using such methods to evaluate effects of estrus cycle on behavior and physiology of female rats. Naturally, this paper focused on females because lavage procedure is anatomically specific to female rats. It should be further explored if the effects of a similar acute daily stressor that elicits a similar degree of non-habituating physiological changes in males affects their stress response phenotype.

## Supplementary Materials

Figure S1: Light conditions impact performance on the EPM; Figure S2: Lavage does not impact initial anxiety-like responses to EPM; Figure S3: Extinction based on estrous phase on day of extinction testing.

## Author Contributions

Conceptualization, KD, AV, RN, SA and MM; methodology, KD, AV, RN, SA and MM; formal analysis, KD, AV, and SA; investigation, KA, AV, RN, and SA; resources, AV and MM; writing—original draft preparation, KD; writing—review and editing, KD, AV, RN, SA and MM; visualization, KD, AV, and SA; supervision and funding acquisition, AV and MM. All authors have read and agreed to the published version of the manuscript.

## Data Availability Statement

Data will be available upon request.

## Acknowledgements

We would like to acknowledge Dr. Khadijah Shanazz for her contribution to data collection, participating in a previous version of the manuscript, and providing the drawings for the graphical abstract. We would also like to thank Maddux Dewyea for assistance in estrous cycle evaluation.

The contents of this manuscript do not represent the views of the Department of Veterans Affairs or the United States Government.

