## Supplemental Figures 1-3 for "Vaginal lavage alters behavior, blood pressure and heart rate in female rats"

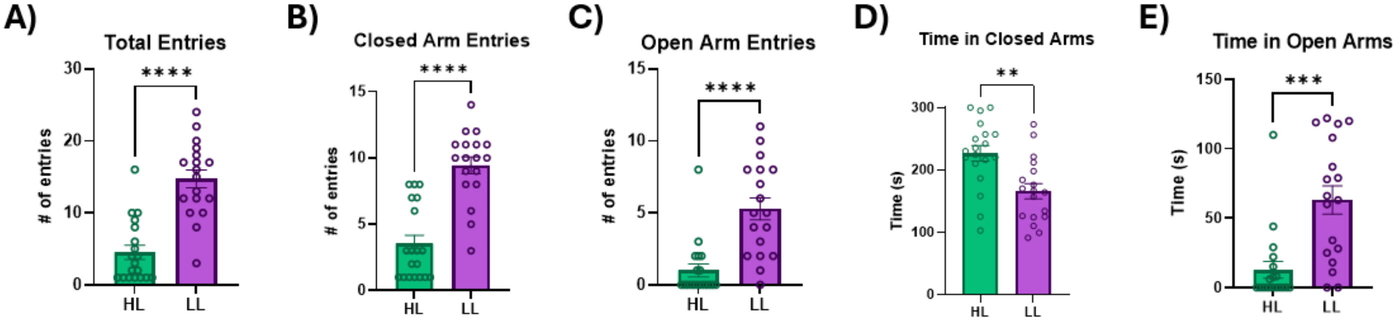


**Supplemental Figure 1. Light conditions impact performance on the EPM.** A) Total arm entries. B) Closed arm entries. C) Open arm entries. D) Time spent in the closed arms. E) Time spent in the open arms. Low light (LL) n = 19, High light (HL) n = 18. **$p<0.0021$, ***$p<0.0002$, ****$p<0.0001$.

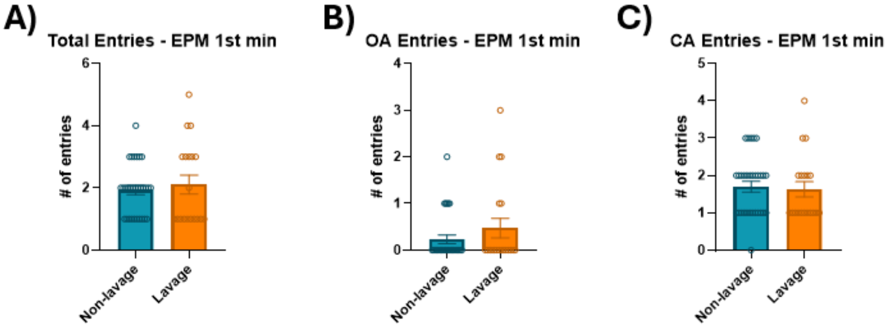


**Supplemental Figure 2. Lavage does not impact initial anxiety-like responses to EPM.** A) Total arm entries. B) Open arm entries. C) Closed arm entries. Non-lavage n = 30, Lavage n = 19.

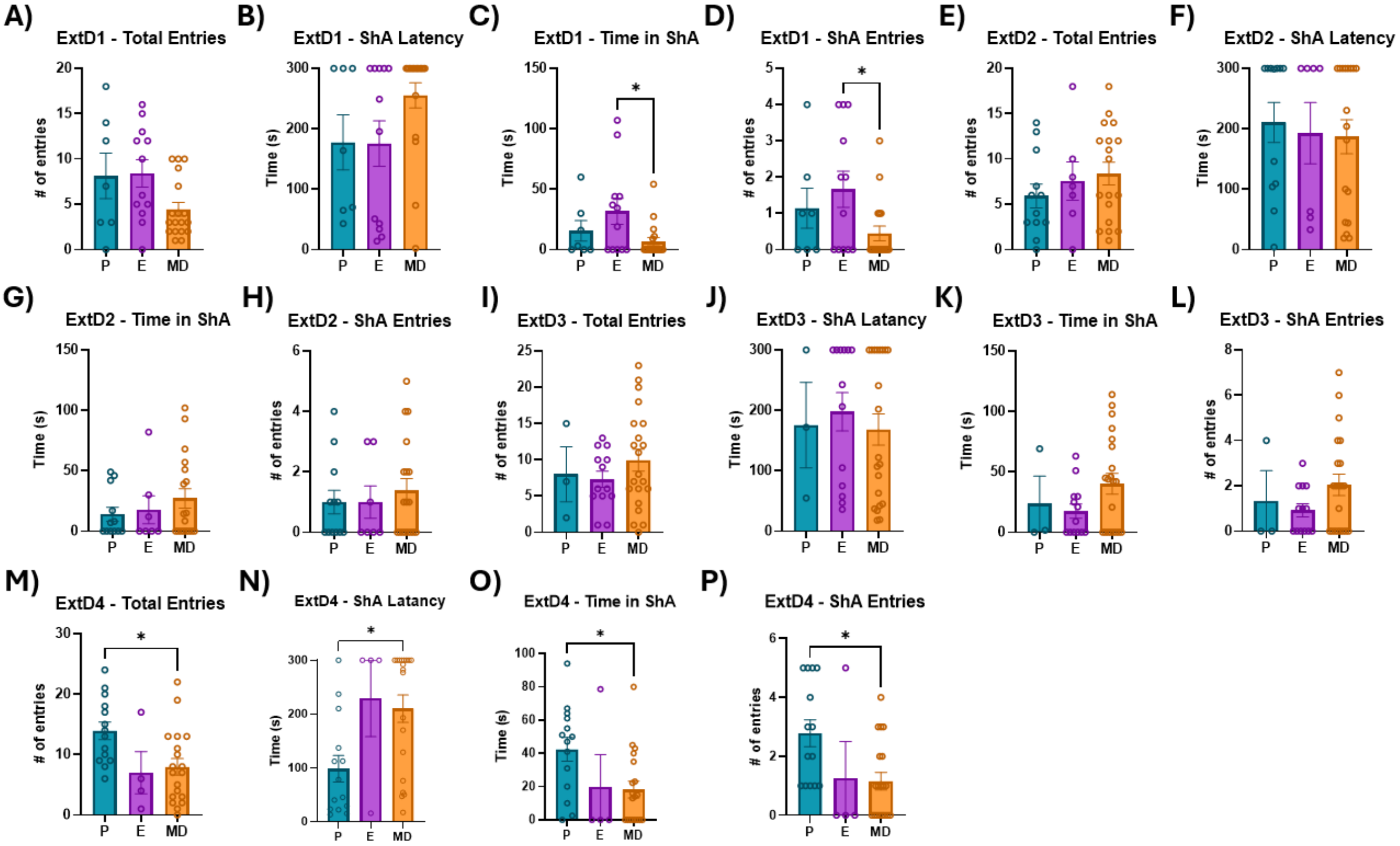


**Supplemental Figure 3. Extinction based on estrous phase on day of extinction testing.** A) Extinction day 1 total entries. B) Extinction day 1 Shock Arm latency. C) Extinction day 1 time spent in Shock Arm. D) Extinction day 1 Shock Arm entries. E) Extinction day 2 total entries. F) Extinction day 2 Shock Arm latency. G) Extinction day 2 time spent in Shock Arm. H) Extinction day 2 Shock Arm entries. I) Extinction day 3 total entries. J) Extinction day 3 Shock Arm latency. K) Extinction day 3 time spent in Shock Arm. L) Extinction day 3 Shock Arm entries. M) Extinction day 4 total entries. N) Extinction day 4 Shock Arm latency. O) Extinction day 4 time spent in Shock Arm. P) Extinction day 4 Shock Arm entries. A-D: P n =7, E n =12, MD n =18. E-H: P n =12, E n =7, MD n =18. I-L: P n =3, E n =13, MD n =21. M-P: P n =14, E n =4, MD n =19. *$p<0.0332$.
